# Computational investigation of seaweed metabolites as potential dual-target antiviral candidates against West Nile and Zika viruses: An integrated study involving molecular docking, ADMET, molecular dynamics simulation, and DFT analyses

**DOI:** 10.64898/2026.12.17.774945

**Authors:** Md. Saifuddin Yeahyea, Rifat Hossain Anik, Mohaimen Ahmed Rijvy, Md. Shah Jalal, Tasnim Islam, Tanvir Hassan Emon

**Author notes:** **Corresponding author** Rifat Hossain Anik, Biochemistry and Molecular Biology Jahangirnagar University. These authors contributed equally to this work (Md. Saifuddin Yeahyea, Rifat Hossain Anik).

## Abstract

West Nile virus (WNV) and Zika virus (ZIKV) are closely related flaviviruses, which are responsible for severe neurological problems, such as encephalitis, meningitis, microcephaly, long-term cognitive impairment, and even death in serious conditions. Despite their clinical significance, no antiviral agents have been approved for either pathogen, underscoring an urgent demand for novel therapeutic strategies. In this study, we employed an integrative computational approach to investigate seaweed-derived metabolites as putative dual inhibitors targeting the envelope glycoprotein of WNV and the NS2B–NS3 protease of ZIKV. Molecular docking identified three promising candidates: RR015 (CID 163185184), BS008 (CID 163189345), and RR032 (CID 11711857) with binding affinities of –6.52, –5.70, and –5.87 kcal/mol for WNV, and –11.06, –10.31, and –8.22 kcal/mol for ZIKV, respectively, substantially surpassing the docking scores of the control drug Favipiravir. Pharmacokinetic (PK) and toxicological profiling were then implemented to predict favorable ADMET (absorption, distribution, metabolism, excretion, and toxicity) characteristics, where BS008 (CID 163189345) and RR032 (CID 11711857) demonstrated better drug-likeness and fewer toxicological concerns. These two marine metabolites were then subjected to molecular dynamics (MD) simulations, which clearly supported their structural stability through consistent RMSD, RMSF, Rg, H-bonding, and P-L contact analyses. Post-simulation MM/GBSA analysis additionally supported stronger binding free energies for both leads compared to the control. Complementary DFT calculations further revealed favorable electronic distributions and reactivity patterns. Collectively, these results identify BS008 and RR032 as prospective antiviral candidates, warranting experimental validation for therapeutic development against both WNV and ZIKV.

## 1. Introduction

WNV and ZIKV are widely known arboviruses, which are capable of infecting and replicating in both vertebrates and arthropods (1). Recent ZIKV outbreaks have been associated with microcephaly in unborn fetuses and other neurological complications, collectively mentioned as Congenital Zika Syndrome (CZS) (2). WNV, on the other hand, results in mild febrile illness as well as severe complications such as meningoencephalitis, paralysis, and seizures (3,4). Both of these viruses share a broadly similar disease burden profile, yet differ considerably in their primary clinical manifestations, collectively making them a persistent and evolving threat to global public health (5,6). WNV envelope glycoprotein is a structural protein that plays a vital role in the attachment and entry of the virus into the host cell (7). By targeting this protein, the entry of the virus into the cell can be blocked, and pathogenicity can be downregulated (8). Alternatively, NS2B-NS3 protease of ZIKV is required for replication of the viral polyprotein and has a role in immune evasion by degrading host proteins like IRF-3 activator, and so inhibiting it with a drug can halt viral replication (9). The envelope protein mediates viral attachment and host-cell entry, whereas the NS2B-NS3 protease is indispensable for viral polyprotein processing and replication. Although the selected proteins perform distinct biological functions, their inhibition can disrupt critical stages of the viral life cycle. Simultaneous computational screening against these two antiviral targets was done to identify compounds with the potential to exhibit multitarget activity against two clinically important flaviviruses.

Natural compounds have played a crucial role in antiviral drug discovery. These molecules often offer an extensive range of chemical structures for pharmaceutical development (10). Studies have demonstrated that natural products, specifically from marine origin, are rich in bioactive chemicals with potential antiviral properties (11). Seaweeds particularly contain structurally diverse metabolites, which have been discovered to disrupt viral replication processes, thereby making them favorable candidates for research (12,13). Current investigations have stated that seaweed-derived metabolites like phlorotannins, sterols, and terpenoids can inactivate viral enzymes and major structural proteins (14). Notably, several seaweed-derived compounds have shown promising inhibitory activity against flaviviral targets in recent computational and biochemical investigations, highlighting their untapped therapeutic relevance against emerging arboviruses like WNV and ZIKV (15,16).

Favipiravir (CID 492405) was selected as a control in this study to compare the potency of new marine compounds. Favipiravir is a well-known versatile antiviral drug that was shown to be effective against several RNA viruses, such as flaviviruses like WNV and ZIKV (17). The efficacy of the drug against most viruses is due to its action on highly conserved regions in viral polymerase (18). The compound’s strong ability to suppress ZIKV has been established through both animal studies (in vivo) and human cell culture experiments (in vitro) (19,20). Moreover, in vitro effectiveness of Favipiravir has been demonstrated to result in the elimination of WNV (21). As we consider the inhibitory properties of Favipiravir against ZIKV and WNV, this drug provides a common benchmark for comparative evaluation of the antiviral potential of the compounds extracted from marine algae (22).

Developing a unified inhibitor capable of blocking both WNV and ZIKV functional proteins would be a remarkable advancement in antiviral treatment. Such an approach may provide a flexible and broad therapeutic strategy against flaviviral infections (23). Since both viruses share similar structural and regulatory proteins, these conserved similarities make them suitable for the development of potential dual-target antiviral agents to treat infections caused by these pathogens (24). Moreover, the overlapping geographic distribution of WNV and ZIKV vectors, primarily Aedes and Culex mosquito species, increases the likelihood of co-circulation and co-infection in endemic regions, further strengthening the necessity of broad-spectrum therapeutic development (25). High mutation rates and antigenic variability of arboviruses may progressively reduce the long-term efficacy of single-target antiviral agents, which makes multi-target strategies particularly attractive for sustainable biomedical research (26).

This traditional pathway for identifying novel pharmaceuticals is exceptionally lengthy, costly, and often an unsuccessful process, coming with high rates of failure among drug candidates (27). In order to overcome the limitations of traditional drug discovery approaches, computer-aided drug discovery (CADD) has become a fundamental element of modern medical research (28). By leveraging computational techniques, researchers can efficiently screen vast libraries of small molecules before advancing to experimental validation, significantly reducing both time and cost. Core methodologies like molecular docking and MD simulations play a pivotal role by providing insights into binding stability and informing rational drug design (29). To our knowledge, no scientific investigation has been done to explore seaweed-derived compounds as shared antivirals targeting WNV envelope glycoprotein and ZIKV NS2B–NS3 protease; therefore, we utilized an integrated computational workflow comprising molecular docking, ADMET profiling, MD simulation, and DFT analysis to identify potential dual-target antiviral candidates (30,31). The entire workflow of this research is presented in **Fig 1**.

**Fig 1.**
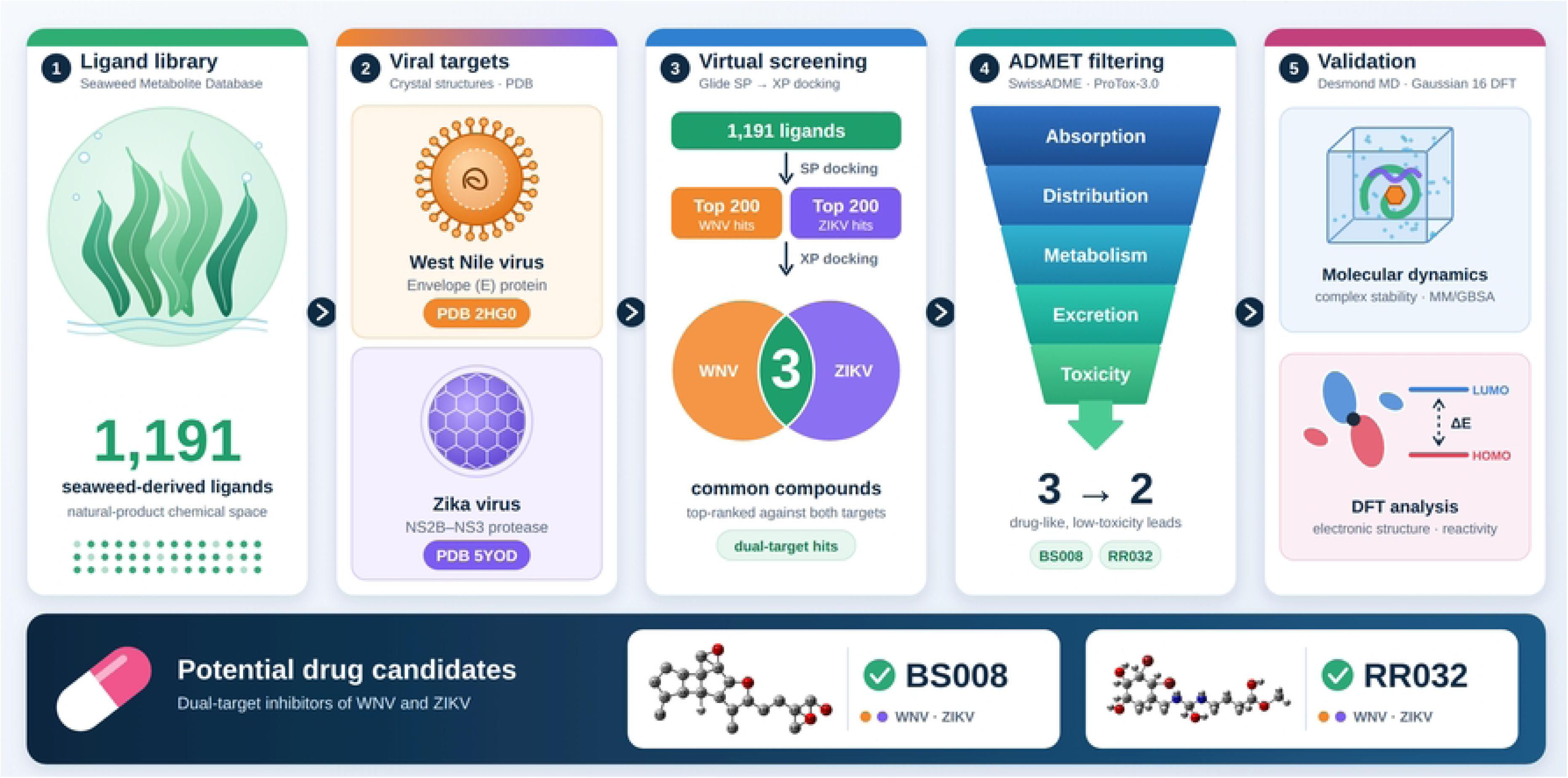
Graphical representation of investigating seaweed metabolites as inhibitors of WNV and ZIKV pathogenic proteins.

## 2. Materials and Methods

### 2.1. Retrieval and preparation of target proteins

The 3D structures of the selected envelope glycoprotein of WNV (PDB ID: 2HG0) and the NS2B-NS3 protease of ZIKV (PDB ID: 5YOD) were downloaded in PDB format from an online database named RSCB Protein Data Bank (https://www.rcsb.org/). The protein preparation module of Maestro v13.5 was utilized to prepare suitable protein structures for computational analysis in the OPLS4 force field. This preparation step included the removal of unnecessary elements like unwanted chains (all other chains except G and H were removed in 5YOD, where no chains were deleted in 2HG0), co-crystallized ligands, and water molecules from the raw protein structure. Subsequently, the addition of hydrogen atoms and the assignment of bond ordering of proteins were done.

### 2.2. Ligand extraction and optimization

Seaweed metabolites are well known for their medicinal values. To utilize the vast therapeutic potential of marine phytochemicals, the Seaweed Metabolite Database (https://www.swmd.co.in/) was used to obtain the 3D structures of 1191 secondary metabolites from red algae (884 compounds), brown algae (274 compounds) and green algae (33 compounds), in MOL format (32). SDF structure of the control drug, Favipiravir (CID 492405), was collected from the PubChem database (https://pubchem.ncbi.nlm.nih.gov). For the general ligand optimization process, LigPrep tool of Maestro v13.5 was utilized, where the ionization states were generated using Epik at pH 7, in the OPLS4 force field.

### 2.3. Molecular docking of ligands against viral proteins

Molecular docking activity was performed to identify ligands with the best binding affinities to target proteins, using Maestro v13.5’s Glide module (33,34). This step involved blind docking of Favipiravir to WNV E-glycoprotein to identify the precise binding site of the control in the protein. That site was targeted for docking with all marine metabolites in standard precision (SP) mode. A simultaneous docking process was also done for the same ligand library against the ligand binding site of the NS2B-NS3 protease. The top 200 compounds for each target protein were subjected to extra precision (XP) docking to ensure the highest accuracy and reliability (35). Grid boxes generated for molecular docking are provided in **S1**. The entire docking process was done in the virtual OPLS4 force field to ensure higher accuracy in protein-small molecule binding (36). The top three common compounds, which showed increased binding affinity with both proteins, were carefully selected for the following analyses. Chemical interactions between leads and protein residues were captured using the Maestro viewer.

### 2.4. PK and toxicological analysis

Pharmacokinetics comprises absorption, distribution, metabolism and excretion (ADME) of a molecule, which determines whether a compound has suitable properties for being a drug or not (37). Three of the selected ligands with the highest binding affinities, along with the control, were subjected to ADME analysis using the free web tool named SwissADME (http://www.swissadme.ch). Subsequent toxicological assessment was done to consider the potential harmful consequences of the leads in the human body, driven by ProTox 3.0 (https://tox.charite.de/protox3/) tool (38). Based on ADMET analysis, two leads were selected for the following simulation studies.

### 2.5. MD simulation analysis

Biological interactions between the potent drugs and their respective targets can be analyzed through MD simulations (39). On the Desmond module of Schrödinger Suite, MD simulation was run for 100 nanoseconds (ns) in the Linux operating system, recording trajectories after every 100 picoseconds. At first, hydrogen bonds, disulfide bonds, and missing side chains were added. To simulate the biological conditions the TIP3P water model were utilized. In order to maintain a 0.15M physiological salt concentration and to neutralize the system, Na+ and Cl- ions were employed. In the NPT ensemble conditions, 1.01325 bar pressure and 300 K temperature were introduced in an orthorhombic box, where the volume was set to 10 × 10 × 10 **Å³** in the OPLS4 force field environment (40,41). Finally, post-simulation MM/GBSA analysis was conducted using the Prime MM/GBSA tool from Schrödinger.

### 2.6. DFT analysis

Understanding a compound’s physicochemical characteristics helps us to comprehend its chemical behavior. Using the Gabedit (2.5.1) software, Amber potential was used for molecular dynamics and conformational search to determine the most stable and lowest energy containing conformers utilizing the Berendsen ensemble at 300 K temperature (42). For geometry optimization, all quantum chemical computations were performed using Gaussian 16 (Revision C.01) (43), utilizing density functional theory (DFT) (44) accompanying CAM-B3LYP (45) and 6-311g+(d,p) basis set (46). The parameters that were calculated include the HOMO-LUMO energy gap (ΔE), which is the difference between the energy of the highest occupied molecular orbital (HOMO) and the lowest unoccupied molecular orbital (LUMO), hardness (η), softness (s), potentiality (µ), and electrophilicity (ω) through the given equations:

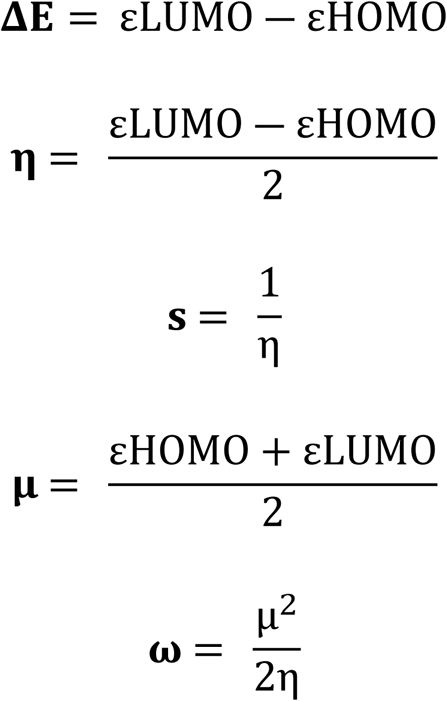

## 3. Results

### 3.1. Analysis of molecular docking

From SP docking results of 1191 compounds against the envelope glycoprotein of WNV and the NS2B-NS3 protease of ZIKV, XP docking of top individual 200 seaweed-derived compounds was performed against the respective proteins, using Favipiravir (CID 492405) as a control. Among all the compounds, the top three common compounds were selected based on their highest docking score against both target proteins in comparison to the control. These selected compounds are RR015, BS008 and RR032, which exhibited docking scores of -6.52, -5.701 and -5.87 kcal/mol against the WNV protein and -11.067, -10.315 and -8.223 kcal/mol against the NS2B-NS3 protease of ZIKV, respectively. Whereas the docking scores of Favipiravir (control) against 2HG0 and 5YOD were -3.188 and -4.566 kcal/mol, respectively. All information related to the identification, XP docking scores, and sources of the top three selected compounds, along with the control, is documented in the following **Table 1**. All selected compounds exhibited more favorable docking scores than the control, indicating that these metabolites may serve as strong candidates for inhibiting the functions of viral target proteins.

**Table 1.** Identification, XP docking scores and sources of the top three selected compounds, as well as the control (Favipiravir).

| **Compound ID** | **XP Docking Score (2HG0) [Kcal/mol]** | **XP Docking Score (5YOD) [Kcal/mol]** | **Source**<br>**(Seaweed)** |
|---|---|---|---|
| RR015 | -6.52 | -11.067 | *Rhodomela confervoides* |
| BS008 | -5.701 | -10.315 | *Stoechospermum marginatum* |
| RR032 | -5.87 | -8.223 | *Rhodomela confervoides* |
| CID 492405 | -3.188 | -4.566 | N/A |

### 3.2. Analysis of PK studies

The PK studies or ADME analysis of the compounds BS008, RR032, and RR015, and the control were done, which constitutes an important and resource-efficient phase in initial drug development. The results of the ADME analysis are given in **Table 2**. For all of the compounds, the number of H-bond acceptors was within the acceptable range (47). Whereas RR015 has more than five H-bond donors, which may adversely affect chemical binding (48). RR015 showed TPSA of 166.01 **Å²**, where molecules with a TPSA ≥ 140 **Å^2^** is likely to be absorbed poorly. Log S (ESOL) reflects the solubility of a compound, and all of the selected compounds exhibited commendable Log S scores (49). For compounds BS008 and RR032, the predicted gastrointestinal (GI) absorption was high, but RR015 failed to show adequate GI tract absorption. BS008 and RR032 demonstrated compliance with Lipinski’s Rule of Five, which suggested commendable drug-like characteristics, but RR015 indicated reduced drug-likeness by violating three Lipinski criteria (50). A bioavailability radar chart (**Fig 2**) was also introduced to evaluate the oral bioavailability of the compounds, presenting six key physicochemical properties (lipophilicity, size, polarity, insolubility, insaturation and flexibility) mapped against optimal ranges for drug-like characteristics. The bioavailability radars of BS008 and RR032 were found within the pink zone, suggesting favorable ADME profiles of these compounds; but RR015 showed deviations in polarity and size, which may indicate lower oral bioavailability (51). The control deviated from the optimal ranges for lipophilicity and insaturation, suggesting that it is highly polar and less lipophilic.

**Fig 2.**
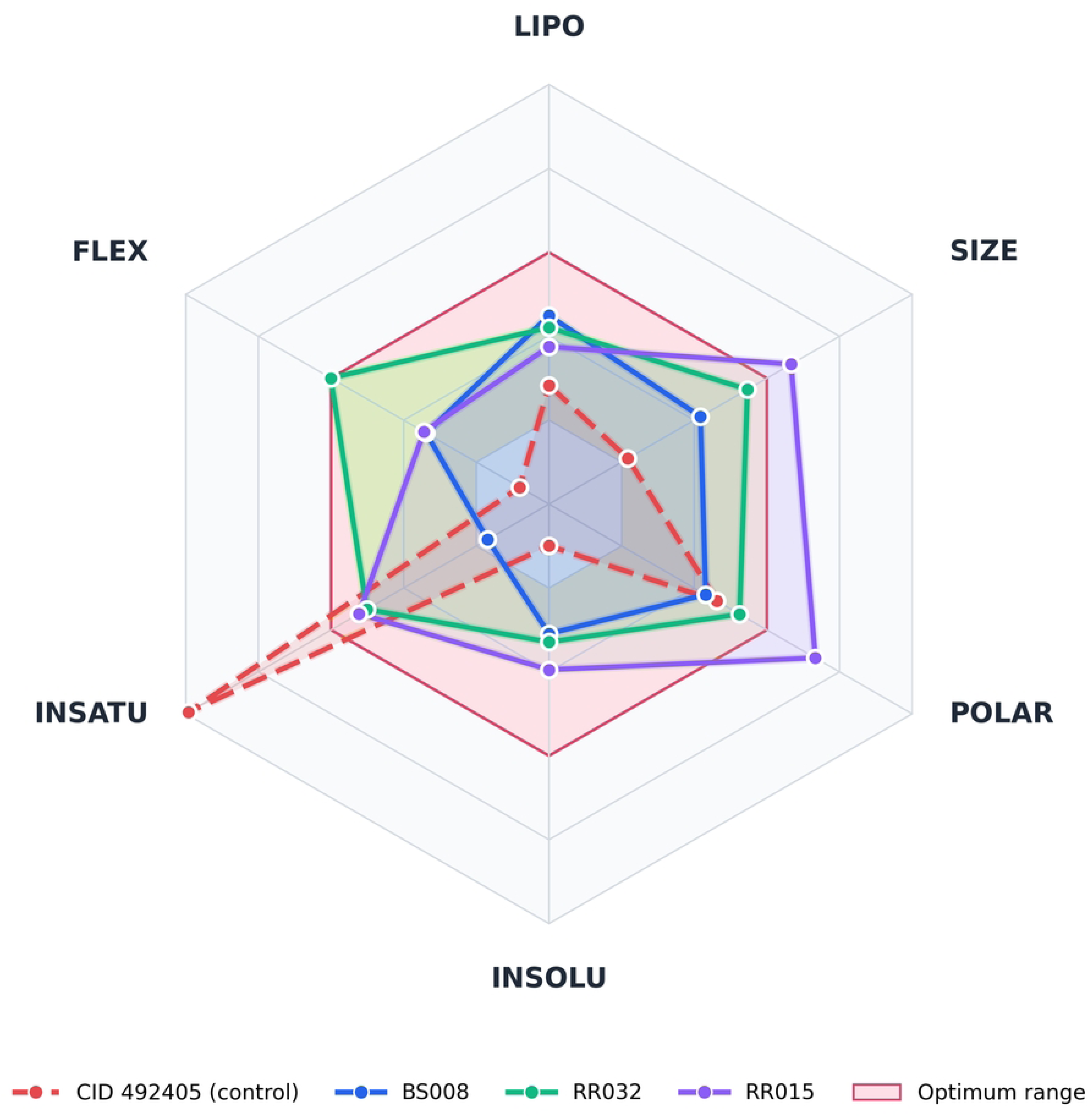
Bioavailability radar of RR015, BS008, RR032 and CID 492405 (control) from the SwissADME tool.

**Table 2.** ADME analysis of CID 492405 (control), BS008, RR032, and RR015.

| **Properties** |  | **CID 492405 (control)** | **BS008** | **RR032** | **RR015** |
|---|---|---|---|---|---|
| Physicochemical Properties | Number of rotatable bonds | 1 | 5 | 9 | 5 |
|  | Number of H-bond acceptors | 4 | 4 | 5 | 9 |
|  | Number of H-bond donors | 2 | 4 | 4 | 6 |
|  | TPSA | 88.84 **Å<sup>2</sup>** | 80.92 **Å<sup>2</sup>** | 107.89 **Å<sup>2</sup>** | 166.01 **Å<sup>2</sup>** |
| Lipophilicity | Consensus Log Po/w | -0.27 | 2.35 | 1.95 | 0.57 |
| Water Solubility | Log S (ESOL) | -0.80 | -3.00 | -3.26 | -3.86 |
| Pharmacokinetics | GI absorption | High | High | High | Low |
| Druglikeness | Lipinski | No violation | No violation | No violation | 3 violations |
| Medicinal Chemistry | Synthetic accessibility | 2.08 | 5.64 | 2.41 | 4.27 |

### 3.3. Analysis of toxicological studies

A toxicity assessment using ProTox 3.0 can suggest compounds with reduced potential for adverse effects, which holds immense significance to therapeutic effectiveness and safety. The toxicity predictions for the three marine metabolites and the control are given in **Fig 3**. LD50 is considered as a prediction of acute fatal toxicity, and a greater LD50 value is preferable for a drug (38). The LD50 values for BS008, RR032 and the control were 2340 mg/kg, 1950 mg/kg and 1717 mg/kg, respectively, indicating lesser chances of toxicity for the leads, compared to the control. But compound RR015 had a much lower LD50 of 467 mg/kg, suggesting a higher risk of toxicity in therapeutic doses. Along with that, RR015 was predicted to be neurotoxic and nephrotoxic with high prediction scores, while BS008 showed neither neurotoxic nor nephrotoxic effects and RR032 only had low potential for nephrotoxicity. All compounds were predicted to be positive for respiratory toxicity. Regarding carcinogenicity, only the control was predicted as active, while all the metabolites were predicted as inactive, indicating an improved safety profile in terms of cancer risk. Overall, BS008 demonstrated most favorable toxicity profile, lacking both nephrotoxic and carcinogenic effects (52).

**Fig 3.**
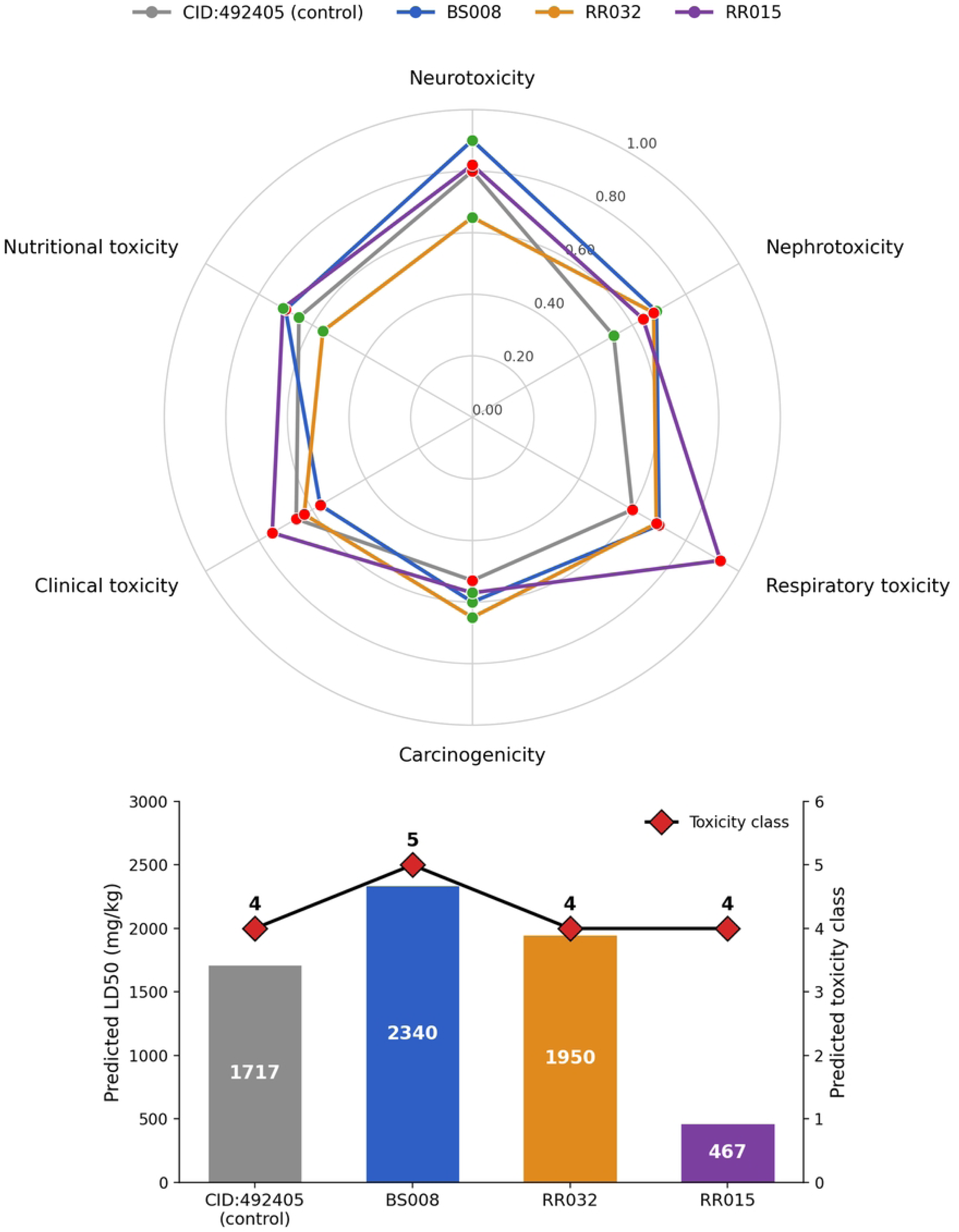
Toxicity prediction of CID 492405 (control), BS008, RR032, and RR015 by the ProTox-3.0 Web server.

### 3.4. Analysis of protein-ligand interactions

The docking analysis displayed that certain amino acid residues of the proteins’ active site were consistently involved across different ligand interactions. Protein-ligand interactions for BS008, RR032 and control are documented in **Table 3**. For the WNV target protein, PHE274 was a common residue, which participated in H-bonding with all three ligands (BS008, RR032 and control) (**Fig 4**). Both leads and the control established hydrophobic interactions with PHE274 and VAL272 residues. THR208 and THR210 were frequently involved in polar interactions. LYS209 and GLU273 were carrying positive and negative charges, which might have facilitated ligand binding by contributing to electrostatic interactions. It was also visible that PHE274, VAL272, THR208, and THR210 were involved in more than a single kind of interaction, making them crucial for the stability and the affinity of the protein-ligand interaction.

**Fig 4.**
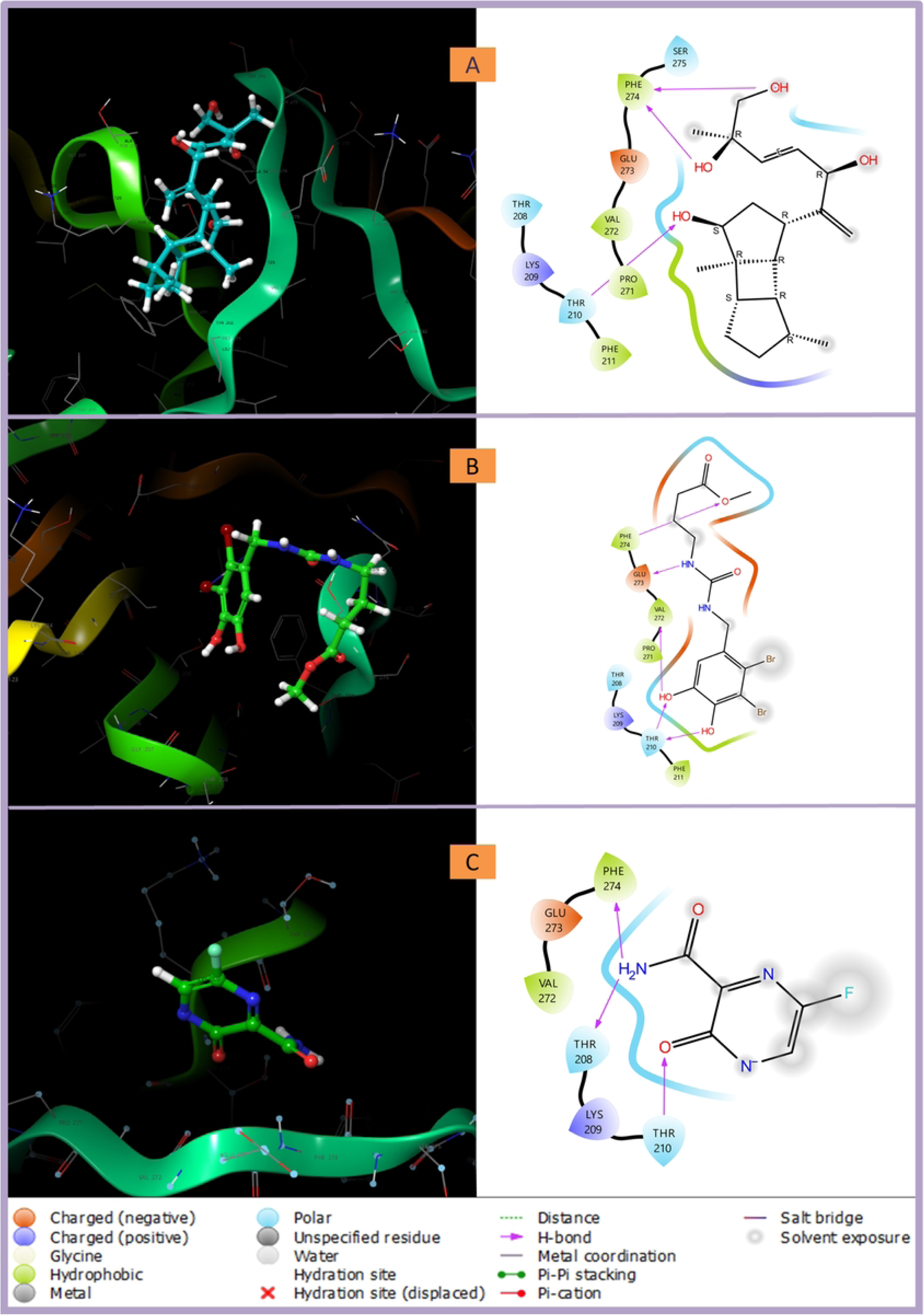
3D (left) and 2D (right) docking interactions between RR032 (A), BS008 (B) and control (C) with the WNV protein.

**Table 3.** The amino acid residues linked with H-bonds, hydrophobic bonds and polar bonds formed between the target proteins and two selected ligands, along with the control.

| **Target Protein** | **Ligand ID** | **Hydrogen Bonds** | **Hydrophobic Bonds** | **Polar Bonds** | **Charged (+ve)** | **Charged (-ve)** |
|---|---|---|---|---|---|---|
| 2HG0 (WNV) | BS008 | THR210, PHE274 | PHE274, VAL272, PRO271, PHE211 | SER275, THR208, THR210 | LYS209 | GLU273 |
|  | RR032 | GLU273, PHE274, VAL272, THR210 | PHE274, VAL272, PRO271, PHE211 | THR208, THR210 | LYS209 | GLU273 |
|  | CID 492405 (Control) | PHE274, THR208, THR210 | PHE274, VAL272 | THR208, THR210 | LYS209 | GLU273 |
| 5YOD (ZIKV) | BS008 | GLU G:54, ALA G:56, GLY G:57 | VAL H:36, VAL H:38, VAL H:40, MET H:41, VAL H:52, LEU H:58, PHE H:46, VAL H:100, PRO H:138, MET G:51, TYR G:52, ILE G:53, ALA G:56, ILE G:59 | GLN H:35, THR H:53, THR H:48 | ARG G:55 | GLUG:54, ASP G:58 |
|  | RR032 | GLY H:39, GLU G:54, GLY G:57 | VAL H:36, VAL H:38, MET H:41, PHE H:46, VAL H:100, ILE G:59, ALA G:56, ILE G:53, TYR G:52 | GLN H:35, THR H:34 | ARG G:55 | GLU G:54, ASP G:58 |
|  | CID 492405 (Control) | GLU G:54, GLY H:39, ALA G:56, GLY G:57 | VAL H:38, PHE H:46, LEU H:98, VAL H:100, PRO H:138, ALA G:56, ILE G:59 | SER H:137 | ARG G:55 | GLU G:54, ASP G:58 |

Similarly, for the ZIKV target protein, all three ligands (BS008, RR032 and control) consistently interacted with different residues across both chains (H and G), which indicated the existence of a stable binding cleft. GLY57 residue of the G chain was involved in forming an H-bond with the leads and the control. VAL38, PHE46, and VAL100 of the H chain and ALA56 and ILE59 of the G chain were engaged in hydrophobic interactions with each lead and the control (**Fig 5**). On the other hand, GLN35 residue of the H chain formed polar bonds with BS008 and RR032. ARG55 of the G chain showed positively charged interactions with all of the compounds, whereas GLU54 and ASP58 residues of the G chain commonly exhibited negatively charged interactions. The corresponding role of both chains indicated a conserved hotspot where the H chain maintained hydrophobic and polar stability and the G chain imposed an electrostatic balance, which maintained consistent ligand interaction.

**Fig 5.**
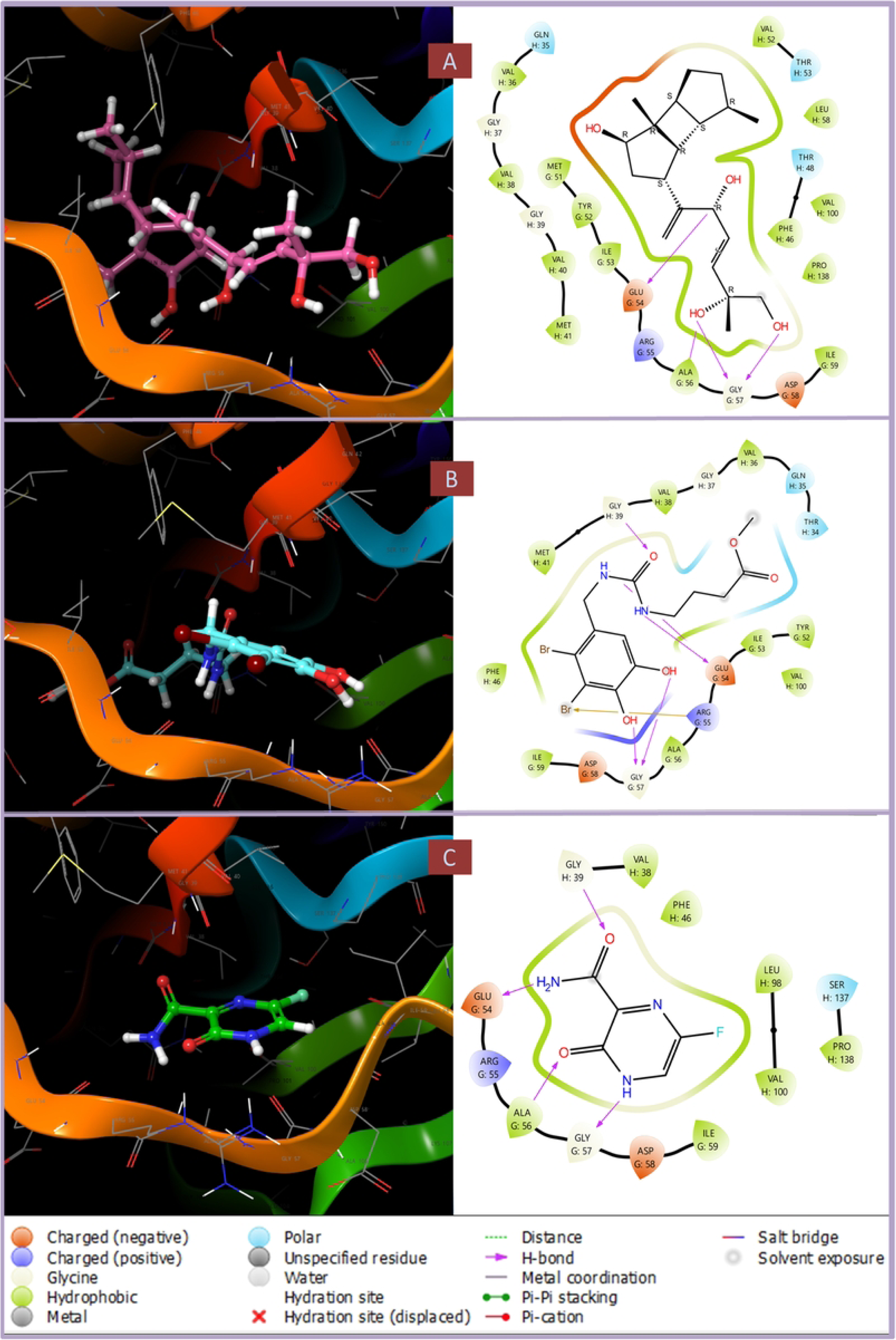
3D (left) and 2D (right) docking interactions between RR032 (A), BS008 (B) and control (C) with the ZIKV protein.

### 3.5. MD simulations

The MD simulation process carried out various critical analyses, where root mean square deviation (RMSD), root mean square fluctuation (RMSF), radius of gyration (Rg), hydrogen bond (H-bond), and P-L contact were assessed. These results provided an in-depth idea about the dynamics of the proteins and ligands during the 100 ns time span.

#### 3.5.1. Analysis of protein RMSD

RMSD is a statistical term that refers to the average deviations of the protein or ligand occurred in the simulation period, which is important for predicting P-L stability (53). For the WNV target protein, as shown in **Fig 6A**, both leads and the control showed a rise in RMSD at the beginning, but the hike sustained longer for the control and RR032 (till 20 ns) than BS008. Average RMSD values for BS008, RR032 and the control were 3.89 **Å**, 6.43 **Å** and 4.62 **Å**, respectively. From the 40 ns to 100 ns timeline, all of the compounds displayed stable linear fluctuations. Here, BS008 not only showed the lowest atomic deviations, but also conveyed the least fluctuations throughout the session.

**Fig 6.**
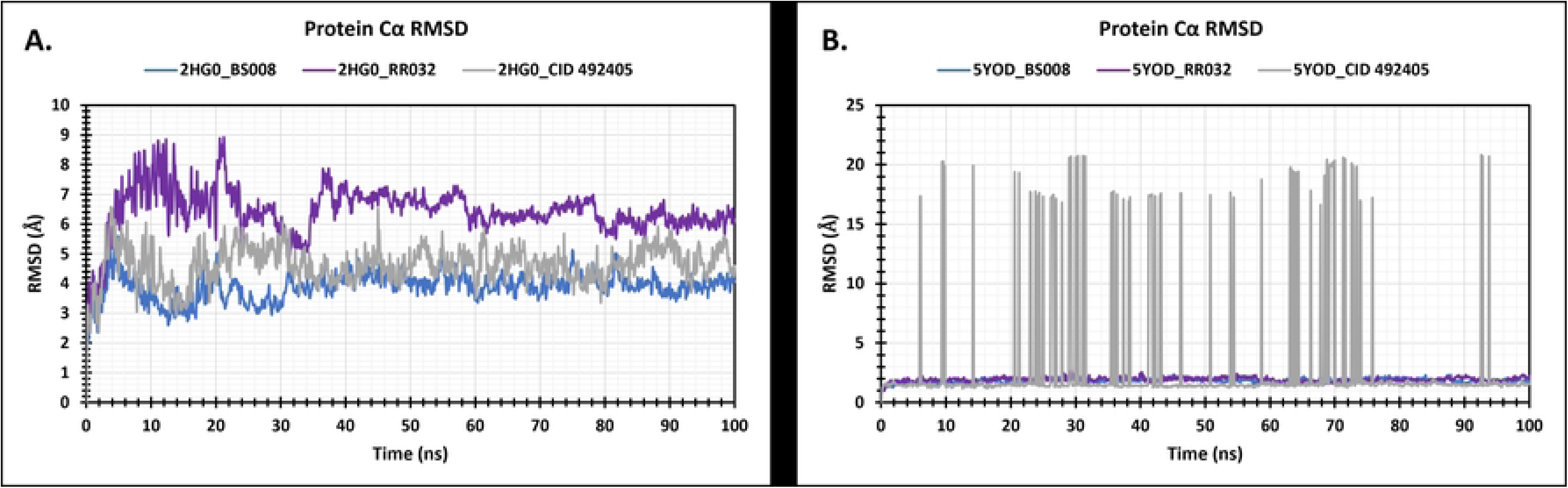
Comparative protein RMSD graphs of target proteins of WNV (A) and ZIKV (B) attached with BS008, RR032 and CID 492405 during 100 ns simulation.

Frequent rise and fall in RMSD for the control ligand with the ZIKV target protein were observed in **Fig 6B**, as values suddenly jumped up to approximately 20 **Å** in irregular intervals and instantly fell, and such abrupt fluctuations continued till the end of the simulation. This type of fluctuation was intense at 20 ns to 40 ns and 60 ns to 80 ns timeframe. This suggested excessive conformational changes of the control-protein complex, which may lead to instability. Conversely, both of the selected compounds showed much less fluctuations with a mean RMSD of 1.85 **Å** for BS008 and 1.91 **Å** for RR032, indicating relatively more stable protein-ligand interactions during the simulation. Based on the explanation, it can be said that BS008 demonstrated better capacity for dynamic stability than RR032 and the control in both scenarios, where the RMSD of viral proteins from West Nile and Zika were considered.

#### 3.5.2. Analysis of ligand RMSD

In this study, RMSD analysis of two leads (BS008 and RR032) and the control was shown against target proteins of WNV and ZIKV, in **Fig 7A** and **S3**. For the WNV protein, RR032 displayed the highest and lowest values of 3.289 and 0.529 **Å**. In the case of BS008, these values were 3.131 and 0.836 **Å**, with lesser fluctuations than the other lead. BS008, RR032 and the control accordingly showed average ligand RMSD values of 1.638, 2.21 and 0.155 **Å**. On the other hand, for the ZIKV protein, BS008, RR032 and the control individually displayed the highest values of 2.765, 2.805 and 0.49 **Å** and average ligand RMSD values of 2.1011, 1.5106 and 0.1893 **Å**, in the respective order (**Fig 7B**).

**Fig 7.**
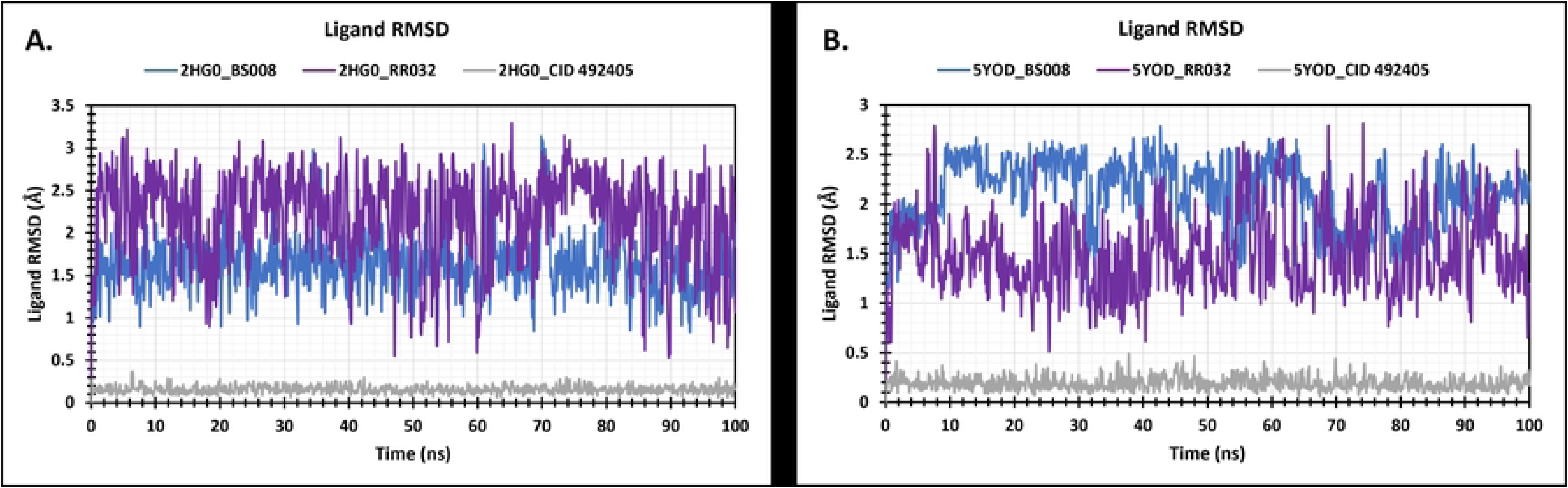
Comparative ligand RMSD graphs of target proteins of WNV (A) and ZIKV (B) attached with BS008, RR032 and CID 492405 during 100 ns simulation.

In both cases, the lead compounds exhibited higher average ligand RMSD values than the control. However, the average RMSDs of leads were always in the acceptable range of 2-3 **Å** (54), which indicated that lead mobility in biochemical conditions did not exceed the threshold. Thus, both leads maintained considerable ligand RMSDs across the simulation process, referring to overall ligand stability in optimum biochemical conditions.

#### 3.5.3. Analysis of protein RMSF

RMSF deals with fluctuations observed in protein-forming amino acids in contact with the ligands during MD simulation. RMSF values lower than 5 **Å** are usually preferred as they suggest a more stable protein conformation (55). For BS008, RR032 and the control, amino acids in WNV E-glycoprotein showed highest values at GLY102, TRP101, ASN103, and lowest values at HIS144, ILE41 and THR357, respectively (**Fig 8A**). For all three compounds, common peaks were detected at THR76, GLY106, THR248 and GLU390. All of these amino acids showed increased flexibility, where maximum fluctuation was noticed at 60-100 numbered amino acids. The lowest average RMSF was 1.78 **Å**, which was exhibited in the presence of BS008, thus suggesting reduced backbone flexibility in ligand-receptor assembly with this lead (56).

**Fig 8.**
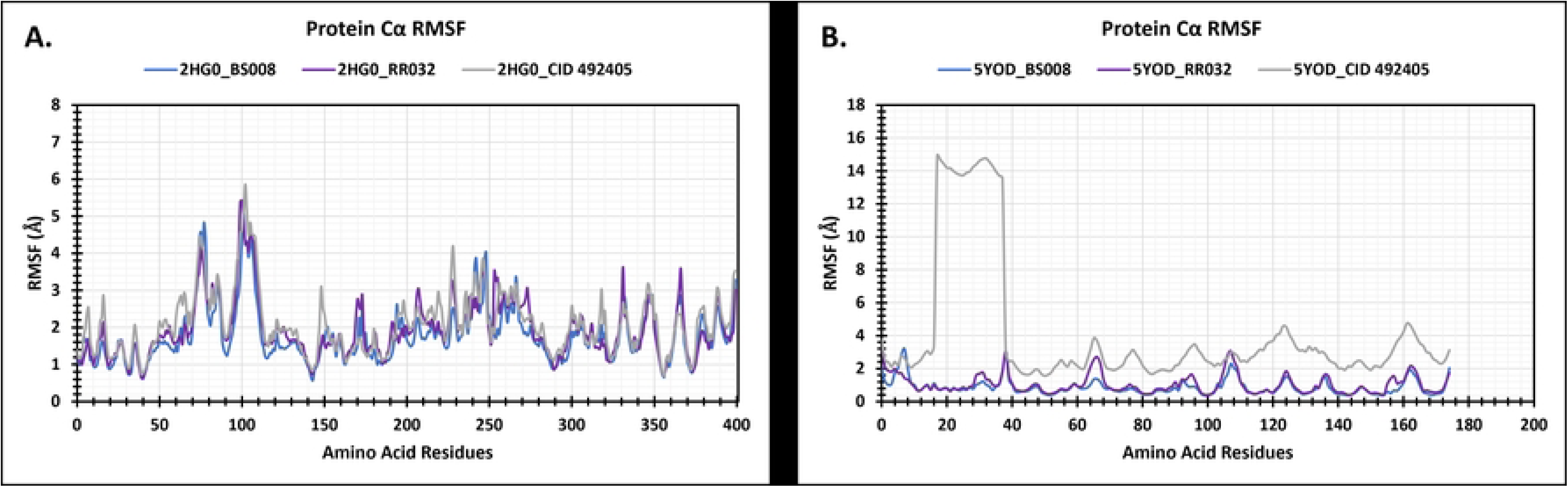
Comparative RMSF graphs of amino acids of target proteins of WNV (A) and ZIKV (B) attached with BS008, RR032 and CID 492405 during 100 ns simulation.

**Fig 8B** depicted low average RMSFs for RR032 and BS008 in conjugation with the ZIKV protein, with corresponding average values of 1.05 **Å** and 0.88 **Å**. Slight fluctuations at THR34, GLU62, GLY103, ASP120 and ASN158 were noticed for both leads. But the case was different for the control, where an aberrant RMSF graph was observed spanning over the amino acids of the G chain, which refers to the NS2B part from the active protein NS2B-NS3 protease. RMSF value reached as high as 14.95 **Å** for VAL67 of the G chain, and such exorbitant RMSF values sustained till VAL87 of the same chain. This entire event suggested that control was mediating weaker structural stabilization with the G chain. Though the fluctuations were lesser with the amino acids of the H chain, still the values were higher than both leads, with an average RMSF of 4.03 **Å**, suggesting that both leads performed better than the control in stabilizing protein structure.

#### 3.5.4. Analysis of Rg

Rg demonstrates the compactness and mobility of viral proteins in association with their ligands(57). In **Fig 9A** and **Fig 9B**, Rg values of test ligands with 2HG0 and 5YOD are shown in the corresponding order, for a 100 ns timeline. In both of the cases, higher fluctuations and increased average Rg values for the leads (BS008 and RR032) than the control drug were observed. In the case of 2HG0, average Rg scores were 4.64 **Å**, 3.82 **Å**, and 2.31 **Å** for RR032, BS008 and the control, respectively. Among the two leads, RR032 expressed extensive fluctuations at 30 ns to 70 ns interval, posing a clear contradiction to the overall steady fluctuations in BS008’s graph. A similar pattern of Rg values was also observed for the 5YOD protein, where the lowest average value was possessed by the control (2.3 **Å**), the highest was for RR032 (4.7 **Å**) and BS008 exhibited an intermediate value (3.79 **Å**), where BS008 showed moderate oscillations in the entire timeframe. But RR032 showed intense fluctuations from 50 to 100 ns timeframe. Additional information is provided in **S5**.

**Fig 9.**
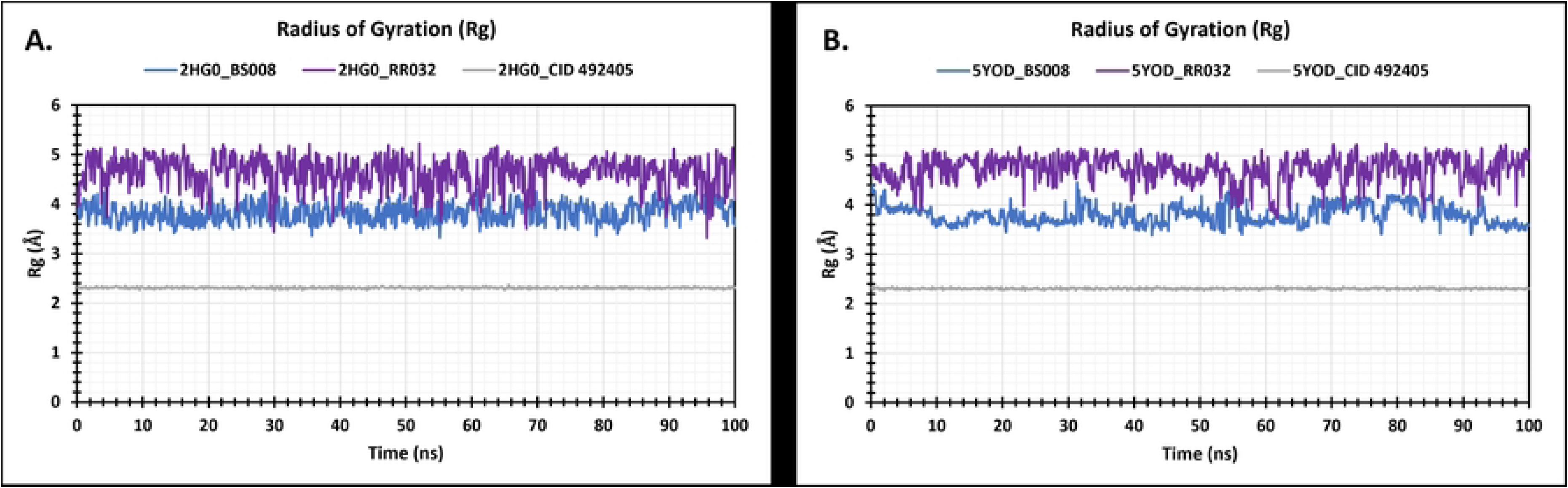
Comparative Rg graphs of target proteins of WNV (A) and ZIKV (B) attached with BS008, RR032 and CID 492405 during 100 ns simulation.

According to the results, both lead compounds were able to maintain consistent Rg trajectories over the entire simulation period, without any continuous increase in Rg values. This suggests the preservation of the overall structural organization of the protein-ligand complexes formed with leads. The observed increase in Rg for both leads relative to the control may reflect conformational adjustments in the binding pocket due to ligand interactions, rather than direct destabilization of the protein structure (58).

#### 3.5.5. Analysis of H-bond formation

Hydrogen bonds are crucial in holding the receptor-ligand complex and maintaining a stable system (59). Over the 100 ns timeframe, BS008, RR032 and the control maintained various dimensions of forming and losing hydrogen bonds with the receptor site of the WNV protein, as shown in **Fig 10A**. Throughout the simulation, average values of H-bonds for BS008, RR032 and the control were 0.55, 1.84 and 2.95, respectively. Though the numbers of H-bond formation in BS008 and RR032 fluctuated a lot, RR032 performed better than the other lead, with consistent H-bonds between 30-80 ns frame. However, the control was able to induce more H-bonds than the leads during the simulation period.

**Fig 10.**
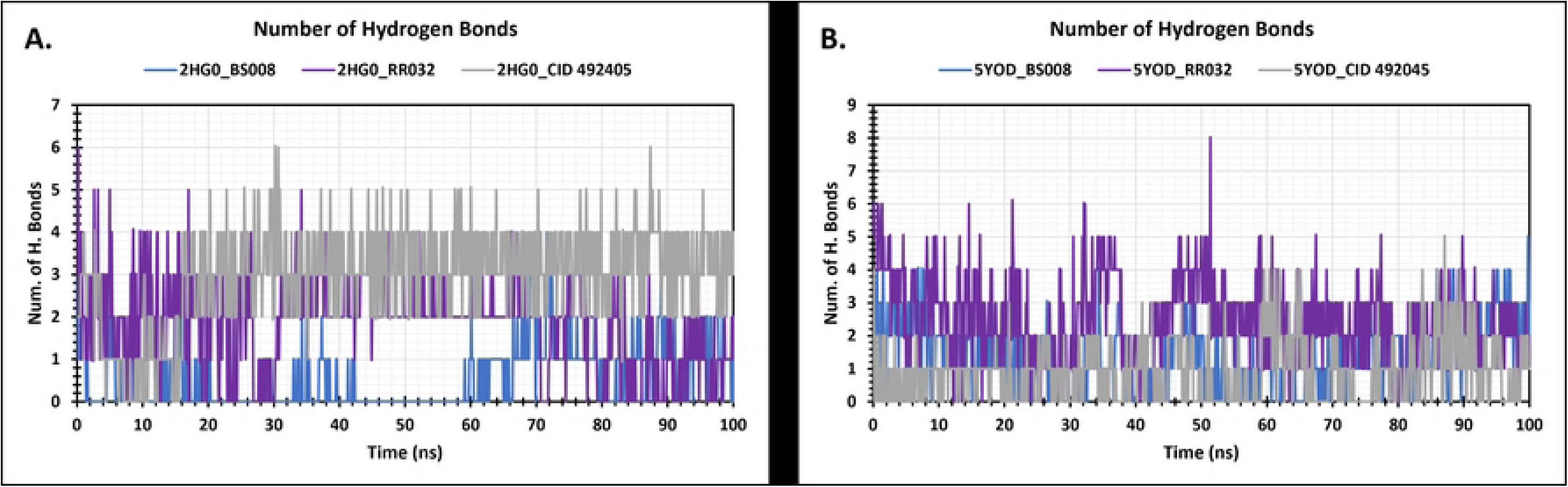
Comparative graphs of H-bond formation by BS008, RR032 and CID 492405 with target proteins of WNV (A) and ZIKV (B) during 100 ns simulation.

Conversely, the lead compounds were able to exhibit greater average of hydrogen bonds with the ZIKV protein than the control, where the average values were 0.89 for the control and 1.4 and 2.5 for BS008 and RR032, respectively. But fluctuations were more in RR032 than BS008, the latter being stably bound with 5YOD. In **Fig 10B**, though RR032 showed a more promising average of H-bonds, a rise in H-bonds was observed in the 80-100 ns interval for BS008, suggesting the dynamic nature of the protein with this ligand and its potential for stronger interactions in biological conditions.

#### 3.5.6. Analysis of protein-ligand (P-L) contacts

SID (simulated interaction diagram) was utilized to study the molecular interactions between ligands and their receptor sites. Various types of non-covalent bonds are shown by the leads with their target proteins, including hydrophobic bonds, ionic bonds, water bridge bonds and hydrogen bonds, possessing different interactions fractions (IFs). Interactions were higher in number in both leads than in the control in WNV-ligand contacts. Control formed more than two interactions with only TYR61 and LYS209 of the WNV protein, holding interactions fractions of 0.4 and 0.2, respectively (**Fig 11C**). RR032, on the other hand, showed multiple interactions at VAL15 (0.025), VAL20 (0.74), HIS263 (0.18), LEU266 (0.16), LYS291 (0.3) and GLU239 (0.85) (**Fig 11B**). 10 amino acids showed such multiple interactions in the graph for BS008, with reasonable interactions fractions (**Fig 11A**). H-bonds were more prominent in RR032; greater interaction fractions for water bridges were found for the control compound. Increased numbers of hydrophobic bonds were observed for BS008, with a reasonable amount of H-bonds and water bridges.

**Fig 11.**
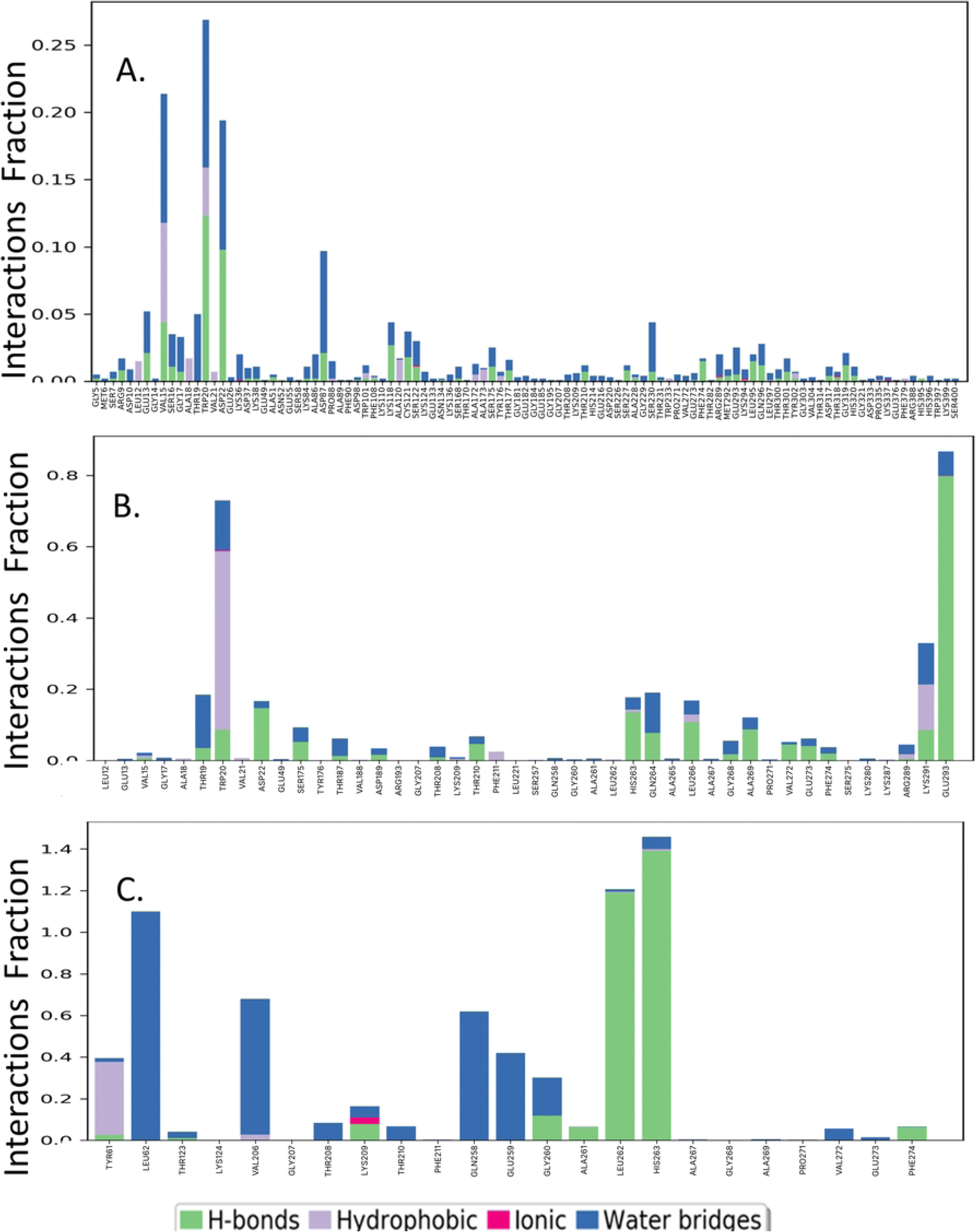
P-L contacts after simulation of BS008 (A), RR032 (B) and control (C) with WNV protein.

In the case of the ZIKV protein, BS008 demonstrated the most constant interactions, with 8 amino acids showing three distinct types of interactions (**Fig 12A**). Among these amino acids, TYR52 (0.14), ARG55 (0.08), ALA56 (0.53), ASP58 (0.15) and GLU62 (0.06) are from the G chain, and from the H chain, MET41, LEU98 and ALA106 are included with Ifs ranging from 0.13 to 0.28. But for RR032 (**Fig 12B**) and control (**Fig 12C**), a gradual decrease in interactions fractions was observed for both ligands. Occasional peaks were served at G-GLU54, G-ARG55, G-ASP58 and H-GLY39, H-ALA106 by RR032. Though the control formed a lot of different bonds with various amino acids, interactions fractions were below 0.05 for most of them. P-L contacts thus provided a comprehensive idea about the overall molecular interactions between receptor and ligands.

**Fig 12.**
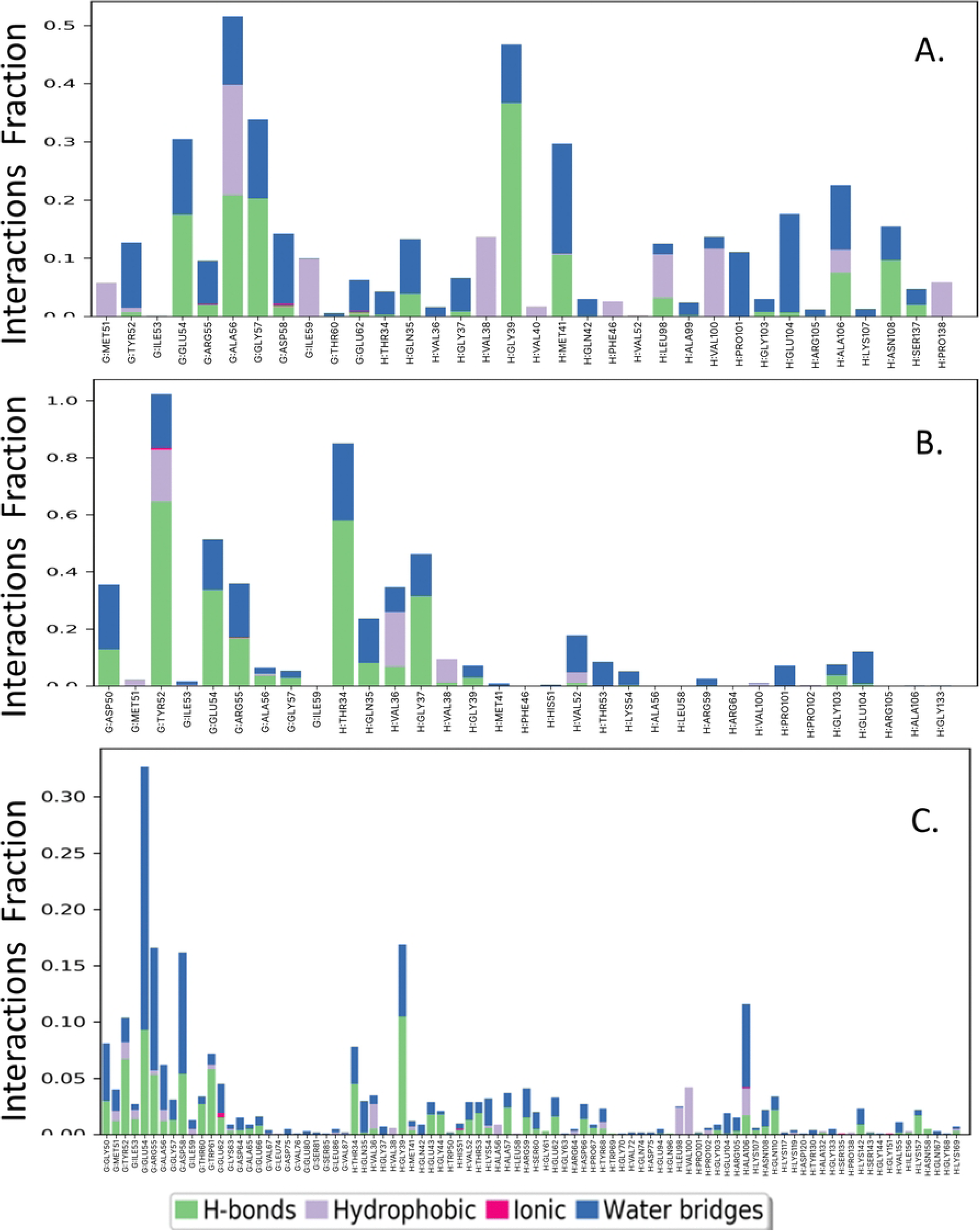
P-L contacts after simulation of BS008 (A), RR032 (B) and control (C) with ZIKV protein.

### 3.6. Analysis of post-simulation MM/GBSA

The MM/GBSA technique was utilized to predict the binding free energies of the target protein–ligand complexes of ZIKV and WNV, after the course of 100 ns MD simulations. For the WNV protein, ΔG Bind values were –18.38, –14.46, and –5.09 kcal/mol, respectively (**Fig 13**). Both leads were therefore substantially more favorable than the control. For the leads, binding was driven mainly by van der Waals interactions (–20.07 and –22.32 kcal/mol), with additional contributions from lipophilic interactions (–7.26 and –4.40 kcal/mol). The control had much weaker vdW and lipophilic interactions, and its strongly favorable Coulombic energy (–39.65 kcal/mol) was almost entirely offset by a very large desolvation penalty (50.56 kcal/mol), leaving an unfavorable net electrostatic contribution.

**Fig 13.**
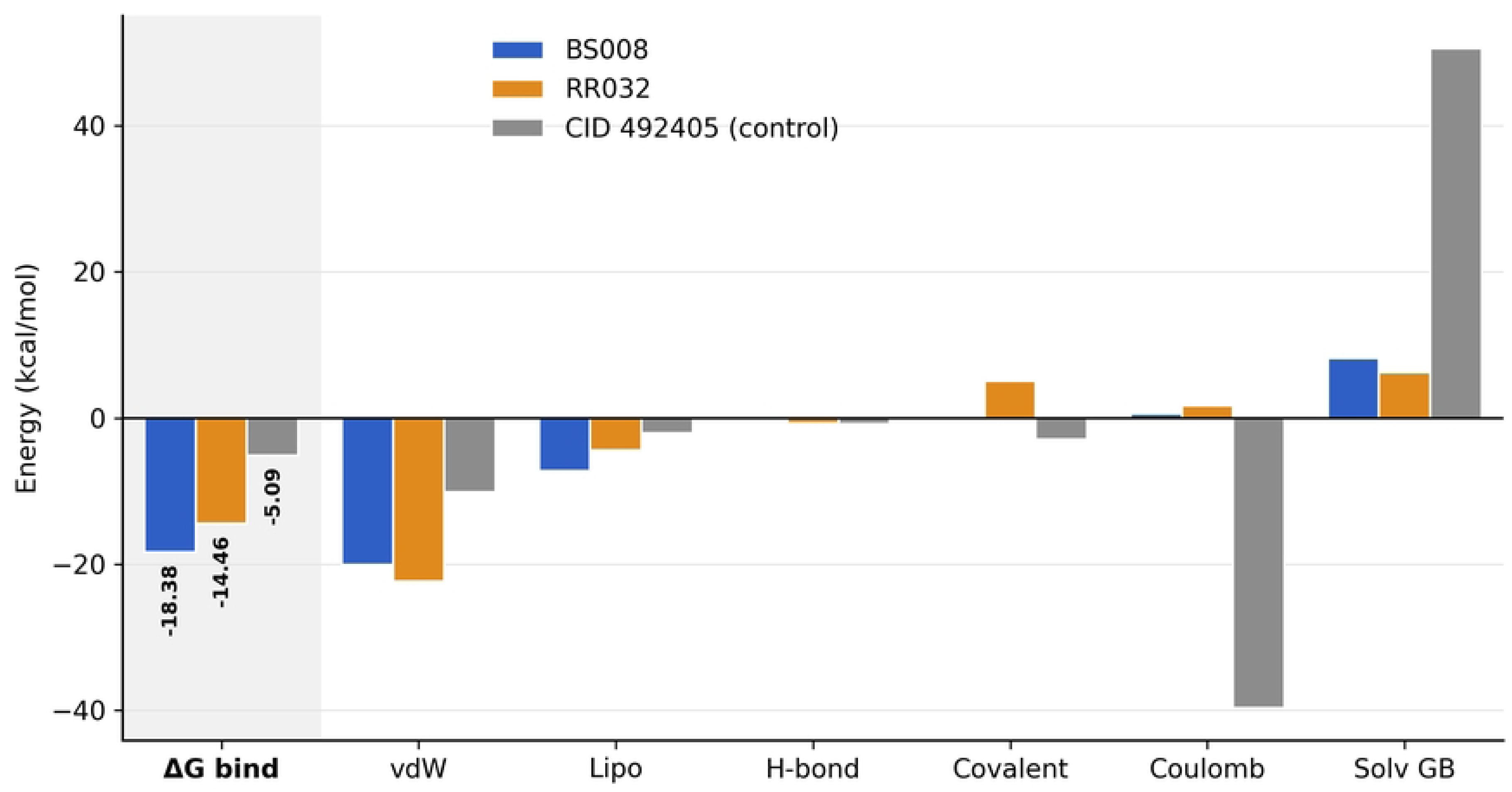
Post-simulation MM/GBSA analysis scores for two leads (BS008 and RR032) and CID 492405 (control) against the WNV target protein.

In the case of the ZIKV protein, BS008, RR032 and the control sequentially showed ΔG Bind values of –23.68, –37.49, and –18.88 kcal/mol, (**Fig 14**), where both leads again outperformed the control. BS008 was stabilized primarily by nonpolar bonds, namely vdW (–33.93 kcal/mol) and lipophilic (–16.14 kcal/mol) interactions. RR032 combined strong vdW interactions (–32.63 kcal/mol) with a markedly favorable Coulombic term (–25.25 kcal/mol) and a stronger hydrogen-bond contribution (–2.17 kcal/mol). The control on the other hand, showed weaker vdW (–15.19 kcal/mol) and lipophilic (–2.88 kcal/mol) contributions.

**Fig 14.**
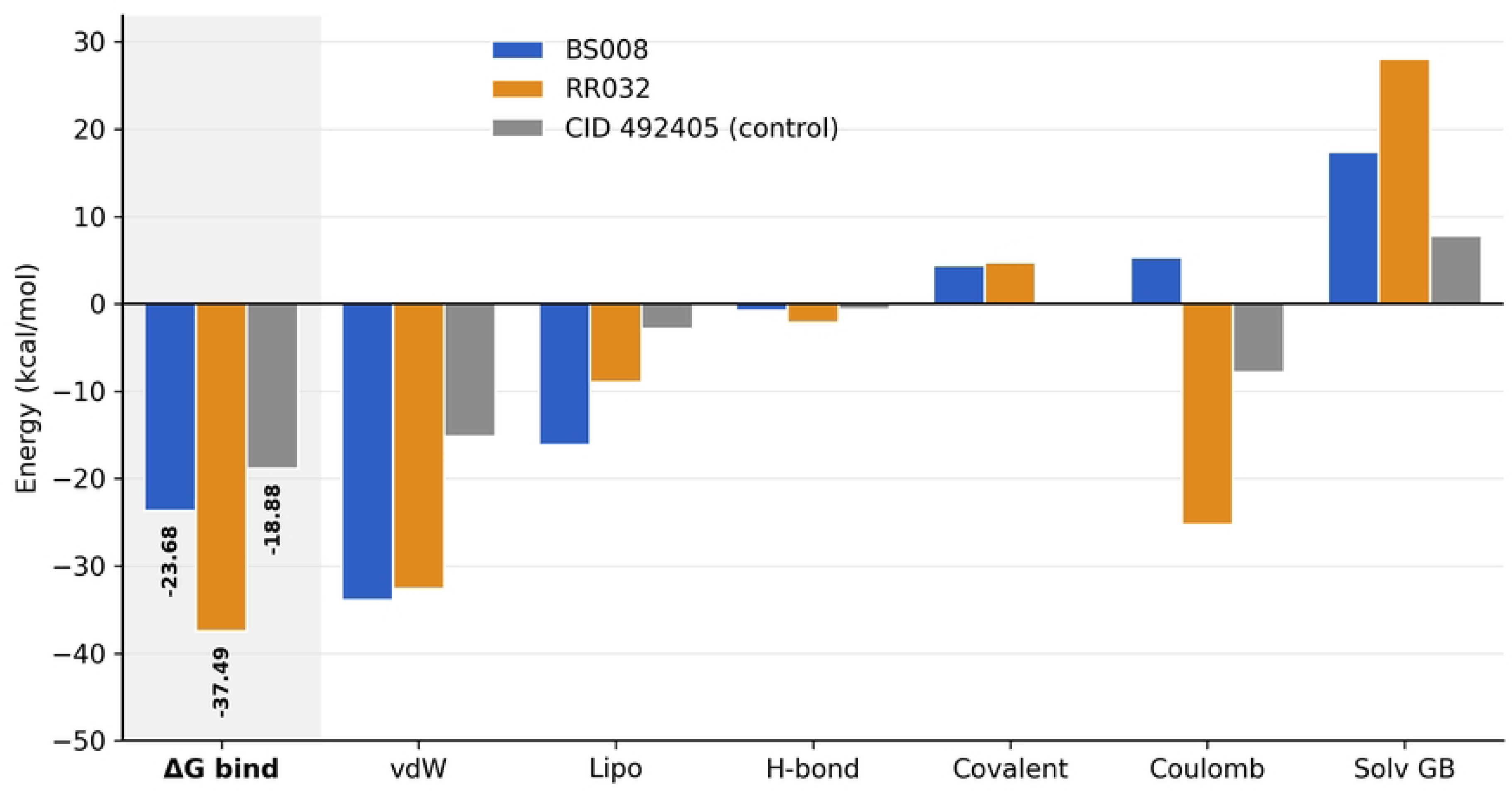
Post-simulation MM/GBSA analysis scores for two leads (BS008 and RR032) and CID 492405 (control) against the ZIKV target protein.

### 3.7. Analysis of DFT studies

After the MD simulation, HOMO and LUMO energy scores were computed for the chosen compounds and the control. Thermodynamic properties such as enthalpy and free energy of the two lead compounds and the control (BS008, RR032 and CID 492405) are (-1081.996; - 1082.079), (-6,138.944; -6,139.031), and (-607.557; -607.603), respectively. Dipole moments of the compounds are 1.023, 2.023, and 5.240 Debye for BS008, RR032 and control, respectively. These compounds also showed HOMO-LUMO energy scores of (-6.993; -0.586), (-6.377; - 1.534), and (-7.001; -3.093) eV in the same sequence, which are exhibited altogether in **Table 4** and **Fig 15**. For each of the compounds HOMO-LUMO energy gap, molecular hardness, molecular softness, chemical potential, and electrophilicity were calculated and they are as follows: ΔE = (6.407, 4.843, 3.908) eV, η = (3.203, 2.421, 1.954) eV, s = (0.312, 0.413, 0.512) eV^-1^, µ = (-3.790, -3.956, -5.047) eV, and ω = (2.242, 3.232, 6.518) eV, in this order: BS008, RR032 and the control. Here, the control showed a better HOMO-LUMO gap (ΔE), lower hardness (η), higher softness (S), higher potentiality (µ) and increased electrophilicity (ω). On the contrary, BS008 and RR032 exhibited higher ΔE and moderate energy scores, indicating lesser chemical reactivity and electron transfer potential.

**Fig 15.**
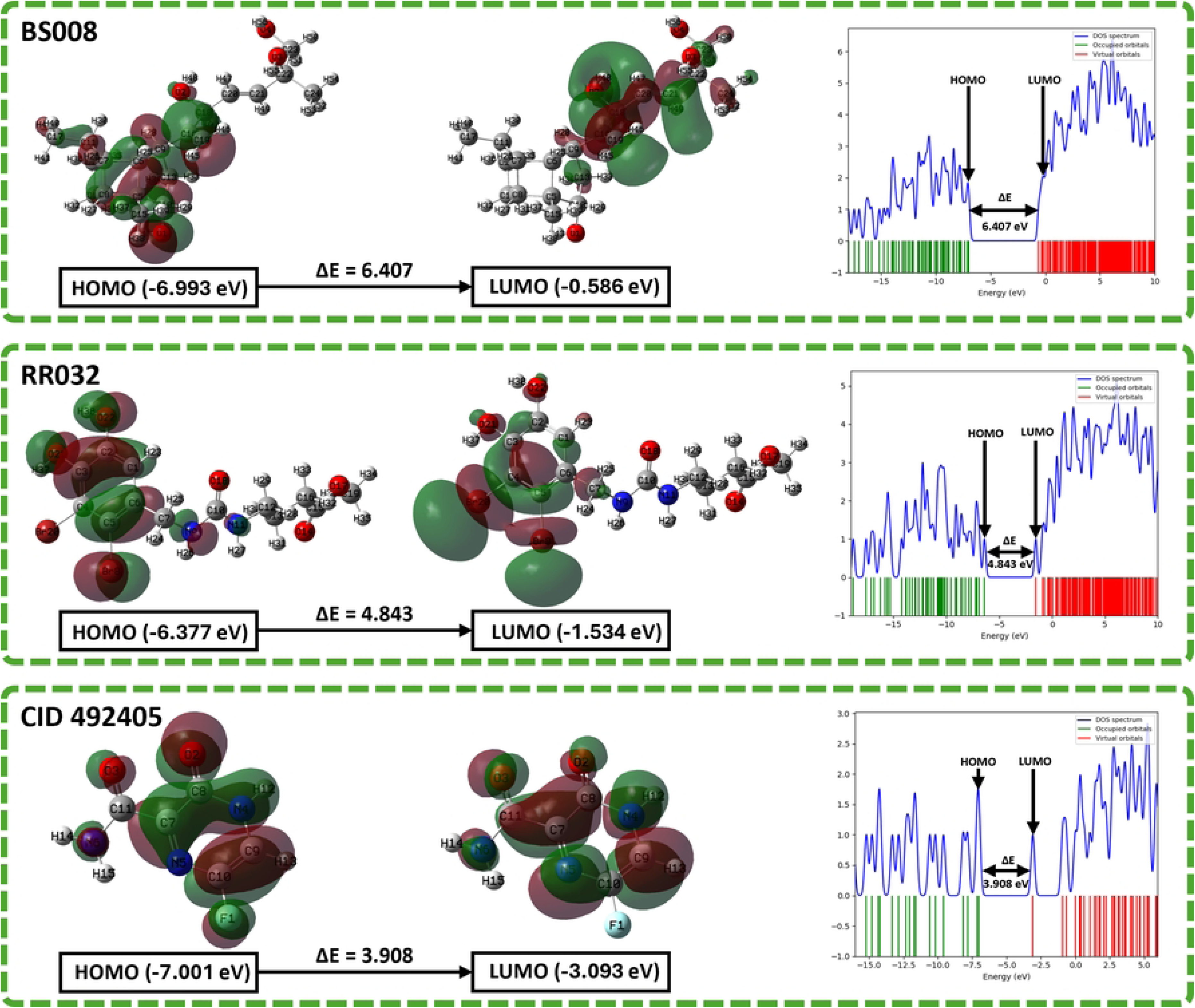
HOMO-LUMO energy gap (ΔE) and DOS plot of BS008, RR032, and CID 492405.

**Table 4.** Molecular formula (MF), molecular weight (MW), enthalpy, free energy, dipole moment, HOMO-LUMO energy gap (ΔE), hardness (η), softness (s), chemical potential (µ), and electrophilicity (ω) of BS008, RR032, and CID 492405 (control).

| **Parameters** | **BS008** | **RR032** | **CID 492405 (Control)** |
|---|---|---|---|
| MF | C<sub>20</sub>H<sub>32</sub>O<sub>4</sub> | C<sub>13</sub>H<sub>16</sub>Br<sub>2</sub>N<sub>2</sub>O<sub>5</sub> | C<sub>5</sub>H<sub>4</sub>FN<sub>3</sub>O<sub>2</sub> |
| MW (Da) | 336.465 | 440.084 | 157.100 |
| Enthalpy (Hartree) | -1081.996 | -6,138.944 | -607.557 |
| Free energy (Hartree) | -1082.079 | -6,139.031 | -607.603 |
| Dipole moment (Debye) | 1.023 | 2.023 | 5.240 |
| *ε*HOMO (eV) | -6.993 | -6.377 | -7.001 |
| *ε*LUMO (eV) | -0.586 | -1.534 | -3.093 |
| ΔE (eV) | 6.407 | 4.843 | 3.908 |
| η (eV*)* | 3.203 | 2.421 | 1.954 |
| s (eV<sup>-1</sup>) | 0.312 | 0.413 | 0.512 |
| μ (eV) | -3.790 | -3.956 | -5.047 |
| ω (eV) | 2.242 | 3.232 | 6.518 |

## 4. Discussion

The global spread of mosquito-borne flaviviruses like West Nile virus (WNV) and Zika virus (ZIKV) has triggered serious, intersecting threats to public health (60). Although these viruses are transmitted by arthropods, they often culminate in severe neurological illness in humans. ZIKV is strongly tied to birth defects like small head size and various nerve disorders (61), while WNV invades the central nervous system, resulting in deadly inflammation of the brain, spinal cord, or weak muscles (62). Despite their substantial clinical impact, no approved antiviral therapy exists today to directly fight these infections, forcing doctors to offer only basic treatment support and rely on drug repurposing (63,64). Recent studies showed that compounds like Phloroglucinol, Cianidanol, L-Rhamnose, Fungisterol, and Sanguinarine have neutralizing potential against WNV envelope glycoprotein (22,53). Other studies suggested some ZIKV NS2B-NS3 protease inhibitors, namely hydroxychloroquine and chlorcyclizine, as repurposed drugs (65,66), and natural compounds such as CID 44418637, CID 163078083 and CID 68734190 (67). Since viruses in the Flaviviridae family share conserved structural and nonstructural proteins and co-circulate in overlapping geographic regions, compounds that are capable of simultaneously targeting critical proteins in WNV and ZIKV may represent a rational and timely approach toward broad-spectrum antiviral therapeutics (68,69).

Natural products have long served as a rich reservoir of pharmacologically active compounds with diverse chemical scaffolds (70). Seaweeds carry an underexplored yet promising source of structurally unique bioactive metabolites (71). Constant exposure to fluctuating salinity, temperature, and solar radiation drives seaweeds to produce discrete protective compounds with shapes and conformations unlike anything seen on land (72). Such substances have demonstrated the capacity to interfere with viral replication mechanisms in multiple experimental studies, suggesting their strong potential as inhibitors of key pathogenic proteins in WNV and ZIKV (73,74). Using various computational methods altogether, including precise binding predictions, thorough pharmacokinetic and toxicity profiling, molecular dynamics simulation and quantum-level analysis, this work investigates numerous seaweed-derived secondary metabolites to identify promising dual-target antiviral agents (75).

Molecular docking of 1191 seaweed metabolites against viral pathogenic proteins identified three top compounds: RR015, BS008 and RR032, all of which showed superior binding affinity than the control against both target proteins. Subsequent pharmacokinetic and toxicological profiling using SwissADME and ProTox 3.0 revealed a clear distinction among the three hits. Here, BS008 and RR032 exhibited high gastrointestinal absorption, favorable water solubility, acceptable TPSA values, and full compliance with Lipinski’s Rule of Five, collectively indicating strong oral drug-likeness (76). Unlike these two leads, RR015 displayed poor pharmacokinetic performance across multiple parameters, portraying low GI absorption, elevated TPSA, and three violations in Lipinski RO5. RR015 also showed poor toxicological properties, with a markedly low LD50 (467 mg/kg) and high predicted neurotoxicity and respiratory toxicity, rendering it unsuitable for further consideration. Both BS008 and RR032 exhibited diverse significant interactions with the target proteins in molecular docking. They established strong H-bonds, hydrophobic bonds and electrostatic interactions with key residues of the receptor sites of respective proteins, which represented their capability to build stable complexes with both of the viral proteins (**Table 3**). It also supported their greater binding affinities towards the target proteins. On the other hand, the control showed fewer interactions with the target proteins, indicating its weaker binding affinity than the lead compounds.

A combination of protein and ligand RMSD, RMSF, Rg, H-bond and P-L contact analyses was done in the 100 ns MD simulation process. This process showed multiple insights about the dynamic behavior of the proteins and the leads when they are interacting with each other, compared to the control. For WNV and ZIKV proteins, BS008 showed impressive protein RMSD and RMSF scores, with lower averages than both RR032 and the control. On the other hand, RR032 demonstrated better averages of H-bond formation for both of the proteins. Both leads portrayed desirable ligand RMSD values, alongside favorable Rg and robust P-L contacts. Post-simulation MM/GBSA analysis showed that both leads substantially outperformed Favipiravir in binding free energy in the simulation. Complementary DFT analysis revealed that both leads possess potential for adequate chemical reactivity, by showing acceptable HOMO-LUMO energy gaps, hardness (η), softness (s), chemical potential (µ) and electrophilicity (ω) (77,78). Though the control exhibited narrower HOMO-LUMO gaps and higher electronic reactivity, the wider HOMO-LUMO gaps of BS008 and RR032 suggest greater electronic stability and may potentially reduce off-target reactivity. However, minor strategic alterations in the chemical structure of the leads may render them better fitted as drug candidates, as other criteria like docking affinity, ADMET, protein RMSD, RMSF, H-bond and P-L contacts indicate much more favorable drug-like properties compared to the control.

Despite the immense potential of in silico research in modern drug discovery, it comes with several limitations as well (79). As a drug works in a complex living system, computational methods often fall short in simulating the complexity of biological systems, including off-target binding events, metabolic transformation pathways and immune modulation responses (80). Moreover, ADMET studies are computational predictions based on structure-based algorithms, which provide valuable but preliminary estimations of the pharmacokinetic behavior of the compounds inside the body and their potential toxicological effects. But for proper scientific validation, in vitro and in vivo research is required. In vivo research that includes live laboratory animals has nowadays raised major ethical concerns (81,82). Additionally, expensive in vitro methods also make them hard to implement in research laboratories with inadequate resources and funding. In such circumstances, computational approaches efficiently prioritize candidates for subsequent experimental evaluation, thus reducing the number of compounds required for laboratory testing. The present study identified BS008 and RR032 as promising dual-target seaweed-derived antiviral leads against WNV and ZIKV, which require experimental confirmation through in vitro enzyme inhibition assays, cell-based antiviral studies, and in vivo animal models to decisively establish their therapeutic efficacy.

## 5. Conclusion

In total, this research presents sound computational data in favor of seaweed-derived metabolites as potential dual-target drug candidates against West Nile and Zika viruses. Using an integrated computational framework comprising molecular docking, ADMET profiling, MD simulations, and DFT calculations, BS008 and RR032 demonstrated higher binding affinities, commendable pharmacokinetic profiles and structural stability when compared to the control drug, Favipiravir. Both leads (BS008 and RR032) exhibited favorable conformational resilience and optimal reactivity, highlighting their potential as lead compounds for dual-target antiviral research. These findings underscore the therapeutic relevance of marine metabolites as valuable chemical reservoirs for antiviral discovery and rational drug design. Future in vitro and in vivo validation, along with strategic structural optimization, may further enhance their selectivity and bioavailability, and thus support the development of effective antiviral therapeutics against these neurotropic flaviviruses.

## Supporting Information

**S1 File:** Grid box dimensions

**S2 File:** Protein RMSD analysis

**S3 File:** Ligand RMSD analysis

**S4 File:** Protein RMSF analysis

**S5 File:** Rg analysis

**S6 File:** H-bond analysis

